# Volgoviridae, a proposed family of tick-associated bunyaviruses, has a quadripartite genome

**DOI:** 10.64898/2026.11.27.769824

**Authors:** Nikolay Popov, Danil Krivonos, Dmitry Fedorov, Alexander Lukashev, Pavel Paramonenko, Alexander Pavlenko, Alexander Manolov, Polina Kuzmichenko, Julia Galeeva, Elena Korneenko, Maria Demerchi, Pavel Ivanov, Jeanne Sanchez-Pimentel, Andrey Vvedensky, Olga Timoshina, Maria Letarova, Andrey Letarov, Vasily Akimkin, Kamil Khafizov, Sergey Alkhovsky, Matvey Agletdinov, Gasan Gasanov, Mikhail Loshmanov, Alexander Agafonov, Artemy Sergeev, Natalia Tupota, Evgenia Ponomareva, Mikhail Kartashov, Lada Maksimenko, Sergey Pashkovsky, Elena Ilina, Vadim Govorun

## Abstract

Metagenomic sequencing of ticks has revealed a vast diversity of novel viruses. Several unclassified tick-associated bunyaviruses, including Volzhskoe tick virus (VTV), have been reported with incomplete genome sequences because some segments escaped detection. We combined sequencing of tick populations with graph-based segment co-occurrence analysis and mining of 1,086 public datasets to resolve the complete genome architecture of a novel, globally distributed family in the order Elliovirales, which we propose to name *Volgoviridae* (type genus *Volgovirus*). We identified the previously missing nucleocapsid (S) segment and discovered a fourth segment, RNA4, which encodes a variable protein of unknown function. Together, these four segments form a quadripartite genome (L, M, S, RNA4). We define 11 species in five genera, nine of them represented by complete genomes. Volgoviridae members appear to lack the NSm protein. Their L-protein is expanded, and the precursor glycoprotein comprises a conserved Gc and an elongated Gn split into a hypervariable head domain (GnH) and a conserved base domain (GnB). All four segments share a conserved Peribunya-like terminal motif. Phylogenetically, *Volgoviridae* forms an early-branching lineage basal to *Tospoviridae*, *Fimoviridae*, *Peribunyaviridae*, and *Cruliviridae*, and its genera are distributed across *Prostriata* and *Metastriata* tick vectors.

**Author summary:** Among the diverse viruses found in ticks, a large group of poorly classified bunyaviruses was previously known only from incomplete genomes: while bunyaviruses typically have at least three genomic segments, only two had ever been recovered for this group. To find the missing segments, we sequenced new tick samples and re-analyzed over a thousand public datasets. Using a network-based co-occurrence approach to link viral sequences found together across samples, we not only recovered the missing third segment but also discovered an unexpected fourth one, revealing a quadripartite genome organization. Comparing these complete genomes enabled us to resolve their evolutionary history and formally classify them. We propose a new viral family, *Volgoviridae*, comprising 11 species across five genera distributed across multiple continents. Together, these findings establish the first complete genomic map of this widespread group of tick-borne viruses and set the stage for experiments to uncover the role of the fourth segment in the viral life cycle.

## Introduction

Ixodid and argasid ticks (order *Ixodida*) represent a major group of hematophagous arthropods acting as vectors and natural reservoirs for a broad spectrum of pathogens [1]. Historically, tick virology focused primarily on epidemiologically significant agents causing severe diseases in humans and livestock, such as tick-borne encephalitis virus (TBEV) and Crimean-Congo hemorrhagic fever virus (CCHFV) [2]. However, the advent of reference-independent high-throughput sequencing (NGS) and metatranscriptomics has fundamentally expanded our knowledge of viral diversity in these ectoparasites [1,3]. Beyond classic arboviruses, total RNA analysis of individual ticks and pools has uncovered a vast, uncharacterized viral landscape, prominently featuring unclassified members of the class *Bunyaviricetes*, as well as the families Chuviridae, Rhabdoviridae, Phenuiviridae, and Flaviviridae [1].

In 2017, the first members of this group were reported: “Ixodes scapularis bunyavirus” (ISB) was identified in the ISE6 tick cell line as paired L and M segments related to Wenzhou shrimp virus 2 [4], alongside Brønnøya virus from Norwegian *Ixodes ricinus* nymphs [5]. In 2020, a related Ubmeje virus was discovered in seabird ticks (*I. uriae*) in Sweden [6]. At approximately the same time, Volzhskoe tick virus (VTV) was described from *Hyalomma marginatum* in Russia (initially represented in GenBank by partial L and M segments only, MN542370.1 and MN542371.1) and has since been detected in Spain [7], Hungary [8], and Kenya (9). Most recently, Mpala tick virus (MTV), a sister lineage to VTV, was discovered in Kenya, where it was found in an unusually broad range of tick species [9].

These viruses belong to the class *Bunyaviricetes* but form a distinct lineage outside any officially recognized family [10]. However, initial metatranscriptomic characterizations described these viruses as bi-segmented, possessing only an L segment (encoding the RdRp) and an M segment (encoding Gn/Gc glycoproteins), while lacking both the NSm protein and a canonical S segment encoding the nucleoprotein (NP) [7,8,10].

The presence of atypical or non-canonical genome architectures is increasingly recognized among divergent bunyaviruses. For instance, *Ixodes pacificus*-associated bunyaviruses (Soberanes and Painter’s Point viruses) carry one or two additional genomic segments of unknown function alongside their RdRp and glycoprotein genes [11]. Given that viral discovery pipelines often miss highly divergent or low-abundance segments, whether the bi-segmented nature of VTV and its relatives reflects genuine biological simplicity or incomplete genomic assembly remained an open question.

In this study, we systematically re-evaluate the genomic architecture and evolutionary relationships of VTV, Brønnøya virus, and related tick-borne bunyaviruses. We demonstrate that these viruses form a well-defined, unified viral family characterized not by a bi-segmented genome, but by a novel multipartite architecture comprising four distinct segments, including two previously uncharacterized additional segments.

## Materials and Methods

### Ticks Collecting

Questing ixodid ticks were collected from vegetation using the standard flagging method along survey routes laid out in various biotopes. The flag, made of light flannel (60 × 100 cm), was dragged over vegetation. Collected ticks were removed with forceps, placed into tubes, and stored at −68 °C for subsequent laboratory analyses. No specific permits were required for tick collection at the surveyed locations.

### Ticks Preparation and Sequencing

Tick pools were homogenized in sterile phosphate-buffered saline (PBS; 137 mM NaCl, 2.7 mM KCl, 10 mM Na₂HPO₄, 2 mM KH₂PO₄, pH 7.5) using a TissueLyser LT homogenizer. The homogenate was transferred to a sterile 1.5 mL microcentrifuge tube and centrifuged at 1200 × g for 2 min to pellet tissue fragments. A 105 µL aliquot of the supernatant was transferred into a sterile 0.5 mL microcentrifuge tube. For enzymatic treatment, a master mix was prepared by combining 0.2 µL DNase I (NEB M0303), 12 µL 10× DNase I buffer (NEB B0303), 0.5 µL RNase A (Biolabmix ER-500), 1.2 µL 1% Tween-80 solution, and 1.1 µL nuclease-free water per reaction.

A 15 µL volume of the enzyme mix was pipetted into each well containing 200 µL of the supernatant. The plate was sealed with adhesive film and incubated at room temperature (18-25 °C) for 30 min, after which it was stored at -80 °C.

Total RNA and DNA were co-extracted using the MagnoPrime UNI kit (NextBio) on a KingFisher Apex automated purification system (Thermo Fisher Scientific). RNA and DNA concentrations were quantified with the Equalbit RNA HS kit (Vazyme) and the Equalbit dsDNA HS Assay Kit (Thermo Fisher Scientific), respectively. Combined RNA and DNA sequencing libraries were prepared using the NadPrep RNA & DNA Library Co-Preparation Module, which included an enzymatic fragmentation step. High-throughput sequencing was performed on a DNBSEQ-G400 sequencer using a DNBSEQ-G400RS high-throughput sequencing reagent set (G400 FCL PE150) (MGI, China).

### Contig Assembly and Taxonomic Annotation

De novo metagenomic assembly was performed using MEGAHIT [12] All assembled contigs shorter than 700 base pairs (bp) were discarded. Taxonomic annotation of the remaining contigs was executed using DIAMOND[13] in the fast mode against the NCBI non-redundant (nr) protein database. For each contig, the top hit was selected based on the highest bit-score.

### Initial Clustering and Sample Mapping

All contigs were clustered using the easy-linclust workflow in MMseqs2 [14] with a 95% nucleotide identity threshold. For each cluster, a list of corresponding source samples was compiled based on the origin of its contigs.

A network graph was constructed using custom Python scripts. In this graph, nodes represent individual MMseqs2 clusters, and edges connect nodes based on the number of shared samples between the corresponding clusters

### Permutation Test of Cluster Isolation

A permutation test is used to evaluate the significance of the connection strength within the target node triad. The empirical cumulative weight of all pairwise edges inside the target group is calculated. The algorithm then performs 10,000 iterations, randomly sampling three nodes from the graph at each step and computing their cumulative edge weight. The empirical p-value is defined as the fraction of permutations where the random triplet’s weight is greater than or equal to the actual target weight.

### Data Acquisition and Preliminary Assembly

Public SRA runs were downloaded with SRA Toolkit prefetch [15]and converted to gzipped FASTQ files using fasterq-dump in split-files mode. Assembly was performed as mentioned above. No taxonomic or origin-based filtering was applied to these assemblies at this stage.

### Homology Search and Iterative Screening

Using the sequence of the *VLV-3* strain as a query reference, the external contigs were analyzed via MMseqs2 in both --search-type 2 and --search-type 3 modes. The retrieved sequences were screened using two criteria: the alignment length exceeded 15% of the query length, and the target sequence length exceeded 50% of the query length. Subsequently, the filtered sequences served as references for a second round of homology search using the same parameters.

All validated sequences were partitioned into three distinct groups corresponding to the three viral segments based on their top MMseqs2 hits.

### Analysis and Segment Linkage

For the L-segment sequences, the amino acid sequences of the RNA-dependent RNA polymerase (RdRp) were identified using Palmannot [16,17]. These RdRp sequences were then clustered at a 95% amino acid identity threshold of RdRp domain.

For the remaining segments (M and S), the open reading frames (ORFs) encoding the glycoprotein and nucleoprotein were predicted. These sequences were subsequently clustered based on an 80% amino acid identity threshold of their respective ORFs

The network graph was constructed according to the aforementioned scheme to evaluate the co-occurrence of the segments in the tick samples. Within this network, connected components were identified. Each component contained distinct segment-specific clusters that consistently co-occur in the same sample, representing putative segmented viral genomes derived from a single virus.

### Global Clustering

Global clustering was performed using MMseqs2 with the parameters -c 0.8 --min-seq-id 0.8 --cov-mode 1 --cluster-mode 2.

To evaluate segment co-occurrence, a global permutation test was conducted across the dataset of sequence clusters. For a given target group of clusters, pairwise co-occurrence was evaluated by summing pairwise similarity metrics, specifically the Jaccard similarity index based on shared sample composition, across all cluster pairs within the group. To test for statistical significance, the observed cumulative similarity score was compared against a null distribution generated by randomly sampling groups of clusters of comparable size from the background pool (1000 permutations).

### Amino Acid Sequence Alignment

Multiple sequence alignment was performed using the centroid sequences of the previously generated clusters. Upon preliminary algorithm testing, for the RdRp and M segment sequences, alignments were executed using MAFFT [18] with the ‘--localpair’ algorithm. For the N segment sequences, the global alignment strategy was applied via MAFFT with the ‘--globalpair’ parameter.

### Structure-Based Alignment for N Protein

To integrate structural information into the N protein analysis, three-dimensional protein structures were predicted using Boltz[19] with MSA on the server. The resulting CIF files were converted into 3di sequences using the Foldseek suite (‘foldseek createdb’, ‘foldseek lndb’, and ‘foldseek convert2fasta’).[20] The 3di sequences were subsequently aligned using MAFFT with the mat3di.out model from FoldSeek repo. The structural 3di alignment was then concatenated with the corresponding amino acid alignment to generate a partitioned dataset.

### Phylogenetic Analysis

Phylogenetic trees were reconstructed using IQ-TREE [21]. For the concatenated N protein dataset, a partitioned analysis was performed using the 3di substitution model [22] for the 3di partition and the Q.PFAM+F+R7 model for the amino acid partition. Global phylogenetic analyses of Bunyaviricetes utilized the Q.PFAM+F+I+R9 model for the proteins of L and M segments

### Segments Co-Evolution

Open reading frames (ORFs) were predicted using Prodigal in metagenomic mode (-meta), and amino acid sequences were aligned with MAFFT using the L-INS-i iterative refinement strategy (--localpair --maxiterate 1000). Maximum-likelihood phylogenetic trees were inferred with IQ-TREE under 1,000 ultrafast bootstrap replicates. For cross-species comparisons, trees were constructed from amino acid alignments, whereas for the VLV-3 dataset, trees were constructed from nucleotide alignments of each segment.

For cross-species comparisons, segment trees were pruned to shared taxa using the *ape* package and midpoint-rooted with *phytools*. Patristic distance matrices were extracted and used in ParaFit tests (*ape*) with 999 permutations to assess global topological alignment and the significance of individual links. Co-phylogenetic relationships were visualized as tanglegrams generated with *phytools*.

For the VLV-3 dataset, each pair of segment trees was restricted to isolates represented by exactly one sequence in both trees, and nodes with bootstrap support < 80% were collapsed into polytomies. Topological congruence was quantified using normalized and weighted Robinson–Foulds distances (*phangorn*)[23], with significance evaluated by a label-permutation test (500 replicates). Topological conflicts between highly supported clades were interpreted as candidate reassortment events and visualized using co-phylogeny plots (*phytools*)[24].

### Host Taxonomic Identification

To isolate and verify the host genetic marker, assembled metagenomic contigs were queried against a non-redundant database of mitochondrial cytochrome c oxidase subunit 1 (COX1) sequences using MMseqs2. Alignments were filtered to retain hits with a minimum length of 300 base pairs and sequence identity above 95%. The coding sequences of these extracted COX1 genes were validated by confirming the presence of the conserved Pfam domain PF00115. Finally, taxonomic profiling of the verified sequences was performed using the Lowest Common Ancestor (LCA) algorithm via TaxonKit [25].

### Segments Structure Annotation

The annotations of domains of the L-proteins was performed by multiple-sequence alignment with other Elliovirales representatives and according to domains from article [26]

M-segment domains were annotated based on transmembrane domains predicted with Phobius 1.01 [27], structural analysis, and cross-species conservation analysis. The domain structure of other glycoproteins was marked according to [28] and [29]. The glycosylation sites were predicted with NetOGlyc-4.0 [30]. The proteolytic sites were predicted with ProP 1.0 [31]

Sequence conservation was quantified as normalized Shannon entropy (1 − H/H_max_) averaged over gapless alignment columns, with H_max_ = log₂(min(20, N)).

## Results

### Sampling and sequencing

A total of 388 individual and pooled tick samples (comprising both unfed specimens and engorged ticks removed from animals, with up to 5 specimens per pool) were collected across Russia mainly from April to October 2024. Of these, 134 samples were identified as *Ixodes persulcatus* and 116 belonged to the genus *Dermacentor*, predominantly *D. reticulatus*. The remaining specimens comprised other species within these genera or belonged to the genus *Haemaphysalis* and *Hyalomma* (S1 Table).

After sequencing and trimming, a total of 1.38 billion reads were obtained. De novo assembly yielded 2.84M contigs longer than 700 nucleotides. Taxonomic annotation against the NCBI non-redundant (nr) protein database identified over 1,000 contigs of viral origin, including members of the families Phenuiviridae, Peribunyaviridae, Nairoviridae, Chuviridae, Rhabdoviridae, and Flaviviridae.

Among these, 50 contigs showed over 99% amino acid identity to Peribunyaviridae sp. (GenBank: WAK75640.1) and Ixodes scapularis bunyavirus (GenBank: WNK16374.1), both classified as Peribunyaviridae in the corresponding NCBI records. Downstream analysis indicated that these sequences correspond to the L and M segments of a virus within the class Bunyaviricetes.

### Detecting S Segment

Given that both segments were consistently detected across multiple samples, we tested their genetic linkage using a sample co-occurrence network analysis. Contigs were clustered by sequence identity, and a graph was constructed in which each node represented an identity cluster and each edge the number of shared samples between nodes. Connected-component analysis revealed that the clusters corresponding to the putative L and M segments were linked by numerous shared samples, suggesting that they belong to the genome of a single viral species. A third cluster, homologous to Soberanes virus segment 2 (GenBank: WZL61374.1, 73% a.a. identity, 32% qcov), was also part of this co-occurring component. A permutation test confirmed that the observed co-occurrence was not expected by chance (p < 0.0001, Methods). Structural modeling of the ORF from the third cluster (AlphaFold Server) revealed high homology to the nucleoprotein (N) characteristic of Bunyaviricetes S segments. This viral species was designated VLV-3 (Volzhskoe-like Virus 3) (Fig 1).

**Fig 1.**
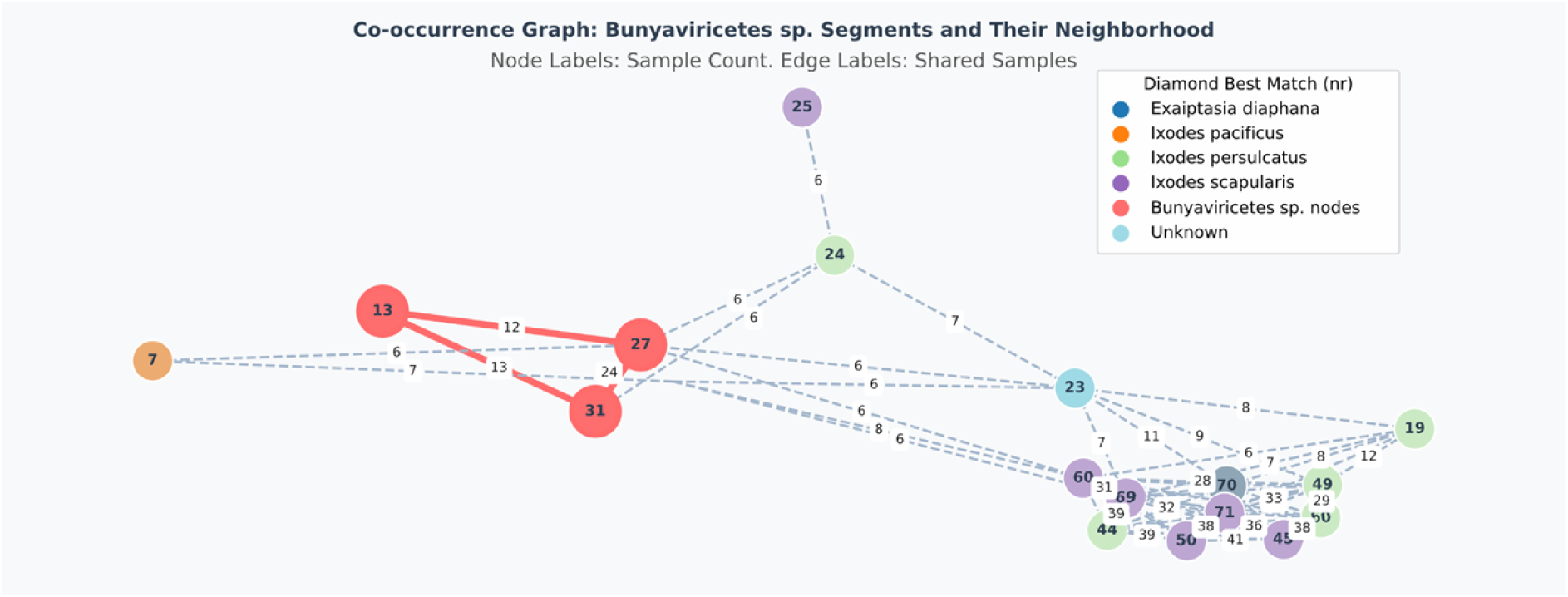
Co-occurrence graph of Bunyaviricetes sp. segments and their neighborhood. Contigs derived from sequencing data were grouped into clusters based on sequence identity, with these clusters serving as the network nodes. Node sizes are proportional to the number of samples that contained each cluster. Edges between nodes represent the number of shared samples between the respective clusters.

The sequences of these three clusters lacked close homologues in RefSeq or the ICTV Virus Metadata Resource (VMR), suggesting that they belong to a novel virus. To investigate further, we retrieved sequencing datasets from the BioProjects associated with the top VLV-3 DIAMOND hits in the nr database, together with additional tick metagenomic and tick virome datasets. In total, 1086 sequencing runs from the NCBI Sequence Read Archive (SRA) were downloaded and assembled de novo (S1 Table). An initial homology search identified 53 L, 43 M, and 59 S segments. These sequences were then used as queries in a second round of homology search, expanding the total yield to 92 L, 85 M, and 132 S segments.

Subsequently, the different segment types were clustered independently. The L segments were clustered based on a 95% amino acid identity threshold of the RdRp region (430 of ∼3000 amino acids of the L segment ORF), whereas the M and S segments were clustered using an 80% amino acid identity threshold of their primary ORFs. This approach yielded 22 clusters for the L segments, 28 for the M segments, and 26 for the S segments.

Following this, a connectivity graph of these clusters was constructed according to the previously described methodology, with the modification that the network was restricted exclusively to the Bunyavirales sequences identified in our sequences and SRA search. In the graph, we identified nine triads of clusters comprising segments of different origin, which we consider to correspond to nine suggestive virus species.

### Phylogeny of the genomic segments

To establish the phylogenetic position of *Volgoviridae*, a maximum likelihood tree was constructed based on the RdRp amino acid alignment of representative *Bunyaviricetes*, using influenza A virus (*Articulaviricetes*) as an outgroup. The topology separated the ingroup into two major orders: *Hareavirales* and *Elliovirales*. Within *Elliovirales*, *Hantaviridae* diverged as the most basal lineage, followed sequentially by *Phasmaviridae*. *Volgoviridae* clustered with a lineage of the Wenzhou-like group (including Wenzhou and Athtab viruses), forming a sister group to an apical clade composed of *Tospoviridae*, *Fimoviridae*, *Peribunyaviridae*, and *Cruliviridae*. These topological relationships confirm that *Volgoviridae* represents a distinct, early-branching family within *Elliovirales* (Fig 2A).

**Fig 2.**
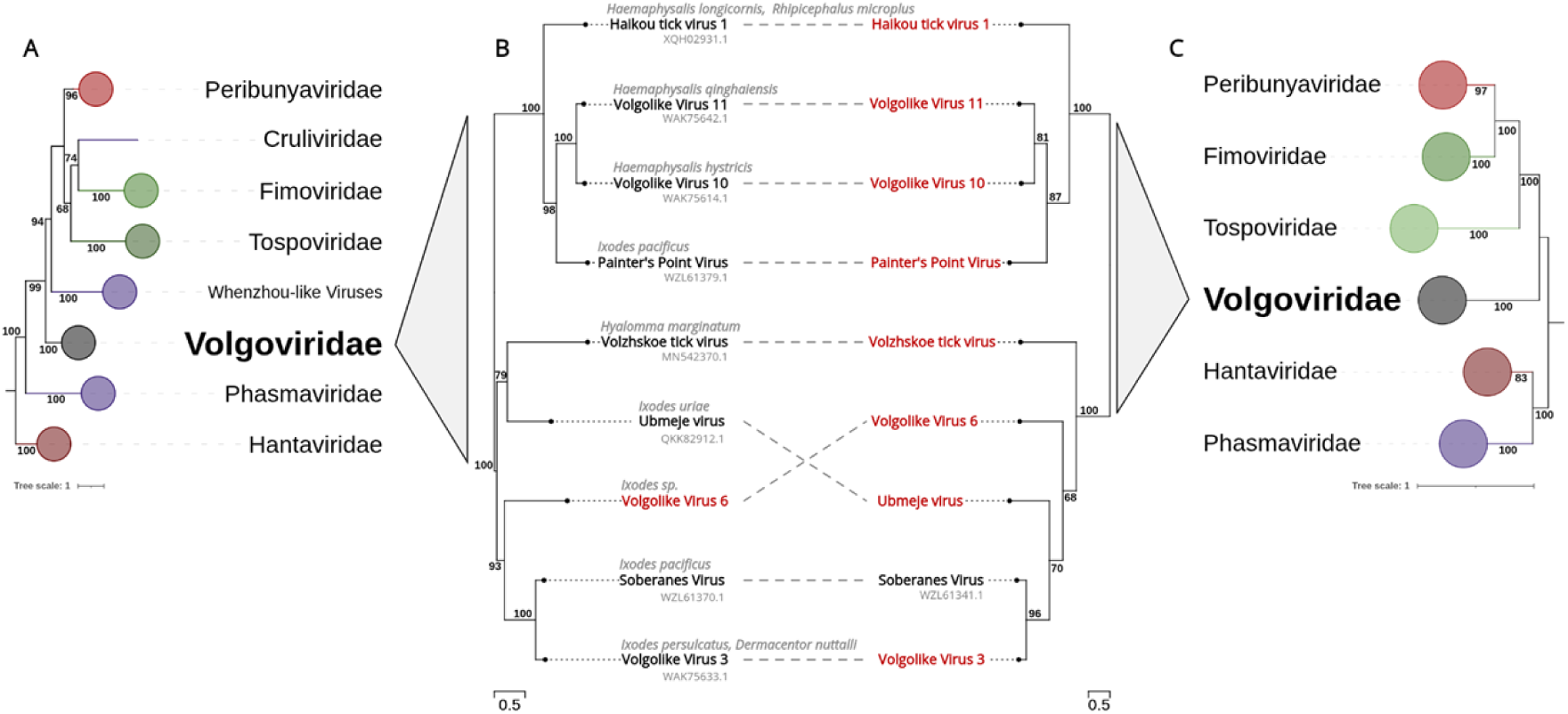
Comparison of phylogenetic trees based on L and S segments. **A)** Position of *Volgoviridae* relative to other families of the class *Elliovirales* based on RdRp. The tree was constructed using the RdRp domain of the L protein and rooted using an outgroup of other *Hareavirales*. **B)** Comparison of trees based on the full-length sequences of the L protein and S protein, including only variants that have pairs with the other segment. Sequences with close homologs in the nr database are colored black and indicated by their accession numbers, while newly discovered sequences are colored red. Brønnøya virus is not shown (because the S segment was not found for it) and forms a clade with Painter’s Point virus. **C)** Position of *Volgoviridae* relative to other families of the class *Elliovirales* based on the S protein sequence. The tree was built based on structural models. All the branches have the bootstrap more than 90.

The phylogeny of the S-segment-encoded nucleocapsid (N) protein was reconstructed using combined sequence and structural alignments. The resulting topology was congruent with the RdRp tree, resolving *Volgoviridae* as the basal sister group to *Tospoviridae*, *Fimoviridae*, and *Peribunyaviridae* within the Peribunya-like clade. (Fig 2C).

In the phylogenetic tree for the M segment *Volgoviridae* formed a monophyletic clade alongside *Fimoviridae*, *Peribunyaviridae*, *Tospoviridae*, and *Cruliviridae*. In contrast, *Phasmaviridae* and *Hantaviridae* occupy distinctly more basal positions in the phylogeny (S1 Fig).

To resolve intra-family diversification, phylogenetic trees across all three genomic segments were reconstructed for representatives of nine species with available complete L, M, and S segments, resolving the viruses into three main clades.

Based on the L segment protein (RdRp) tree, the family splits into several distinct lineages (Fig 2B). The first clade consists of Painter’s Point virus, Brønnøya virus, VLV-10, VLV-11, and Haikou tick virus, forming a distinct lineage whose topology remains consistent across genome segments. Within this clade, VLV-10 and VLV-11 are each associated with specific *Haemaphysalis* species, and Painter’s Point virus is found in *Ixodes pacificus*. Haikou tick virus has been reported in *Haemaphysalis* as well as in *Rhipicephalus* ticks, while Brønnøya virus was detected in *Ixodes ricinus*. The second distinct clade comprises VLV-3 and Soberanes virus, with VLV-6 clustering close to them on the L protein tree. All three viruses have been detected in various Ixodes species. Volzhskoe tick virus (Hyalomma ticks, reportedly across several species) and Ubmeje virus (*Ixodes uriae*) form a sister pair more closely related to each other than to any other viruses in the family. The N protein tree is largely concordant with that of the L protein, the only notable difference being that Ubmeje virus groups slightly closer to the VLV-3/Soberanes clade than VLV-6 does. Overall, these phylogenetic relationships demonstrate the absence of strict host–virus co-speciation among Volgoviridae (Fig 2).

The tree inferred from polyprotein sequences was congruent with that based on the L protein. Cross-species pairwise comparisons revealed significant topological congruence among all genomic segments (ParaFit p < 0.005).

### The fourth genomic segment (RNA4)

To further validate the clustering of the virus segments, we also applied the same network-based approach to all contigs in the dataset, with the modification that clustering was performed using nucleotide identity rather than amino acid identity. This analysis showed that the viral clusters were more strongly linked to each other than to the remaining contigs and revealed a fourth segment associated with the same connected component, providing additional support for the genome organization of VLV-3 (Fig 3A).

**Fig 3.**
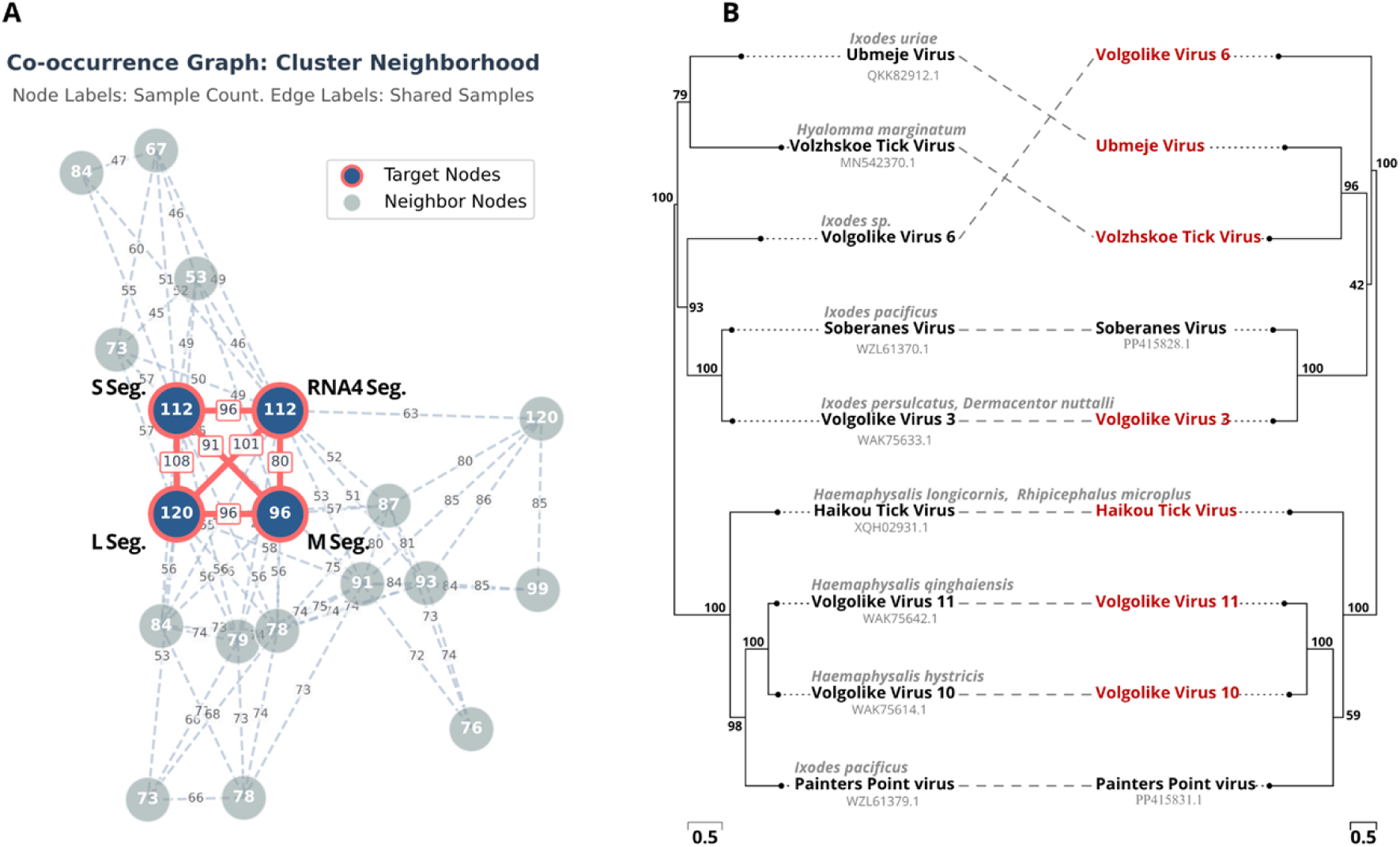
A) Co-occurrence graph of VLV-3 segments and their neighborhood. Contigs derived from sequencing data were grouped into clusters based on sequence identity, with these clusters serving as the network nodes. Node sizes are proportional to the number of samples included in each cluster. Edges between nodes represent the number of shared samples between the respective clusters. B) Comparison of trees based on the full-length sequences of the L protein and RNA4 protein, including only variants that have pairs with the other segment. Sequences with close homologs in the nr database are colored black and indicated by their accession numbers, while newly discovered sequences are colored red.

For the most prevalent virus, VLV-3, which was detected in complete form across 36 samples (Table 1), statistical testing confirmed that its four putative genomic segments (designated L, M, S, and RNA4) form a statistically significant co-occurrence group (p < 0.001). High internal pairwise similarity (J ≥ 0.771) distinctly separates these segments from background contigs, supporting their origin from a viral genome.

**Table 1.** Recovery of complete genomes and full-length coding segments of *Volgoviridae* species across tick samples. «Samples with complete genome» — samples with all four segments present as full-length coding sequences. L, M, S, and RNA4 columns — numbers of samples with the corresponding segment recovered in full coding length.

| Virus Name | Samples Full Genome | L Segment | M Segment | S Segment | RNA4 Segment |
|---|---|---|---|---|---|
| Painter’s Point virus | 2 | 2 | 2 | 2 | 2 |
| VLV-10 | 4 | 6 | 7 | 8 | 8 |
| VLV-11 | 2 | 2 | 3 | 3 | 2 |
| VTV | 1 | 1 | 1 | 2 | 1 |
| VLV-3 | 36 | 57 | 57 | 103 | 105 |
| Ubmeje Virus | 1 | 1 | 1 | 3 | 1 |
| Soberanes Virus | 4 | 4 | 5 | 6 | 6 |
| VLV-6 | 2 | 2 | 2 | 5 | 3 |
| Haikou tick virus 1 | 5 | 5 | 5 | 5 | 5 |

The RNA4 segment was also detected in each of the remaining eight Volgoviridae species for which complete genomes were recovered in this study.

Topological congruence between segment trees was low in absolute terms but consistently higher than expected by chance for all segment pairs (nRF 0.77-0.86, permutation p < 0.002) (S2 Fig A-C) except M-RNA4 (S2 Fig D), indicating a shared evolutionary history. The low congruence likely reflects frequent reassortment, limited phylogenetic signal, or both. Notably, the RNA4 tree was congruent with the L and S trees but not with the M tree (M-RNA4 nRF 0.96, p = 1.0), although given the resolution limits this decoupling should be interpreted cautiously.

No chimeric sequences linking the RNA4 segment to other segments were detected, supporting its existence as an independent genomic segment.

### Genome organization and protein annotation

The L protein of the proposed family Volgoviridae comprises approximately 3,000 amino acids, closely matching the length of Tospoviridae (∼2,880 residues) rather than the shorter L proteins observed in other Elliovirales (∼2,100–2,300 residues). Following the canonical architectural model of Elliovirales, we partitioned the L protein into five conserved domains based on alignment with tomato spotted wilt orthotospovirus (TSWV): the N-terminal endonuclease (N-Endo), the vRBL/linker, the RdRp core, the Mid domain containing the cap-binding domain (CBD), and the C-terminal domain (CTD) (Fig 4).

**Fig 4.**
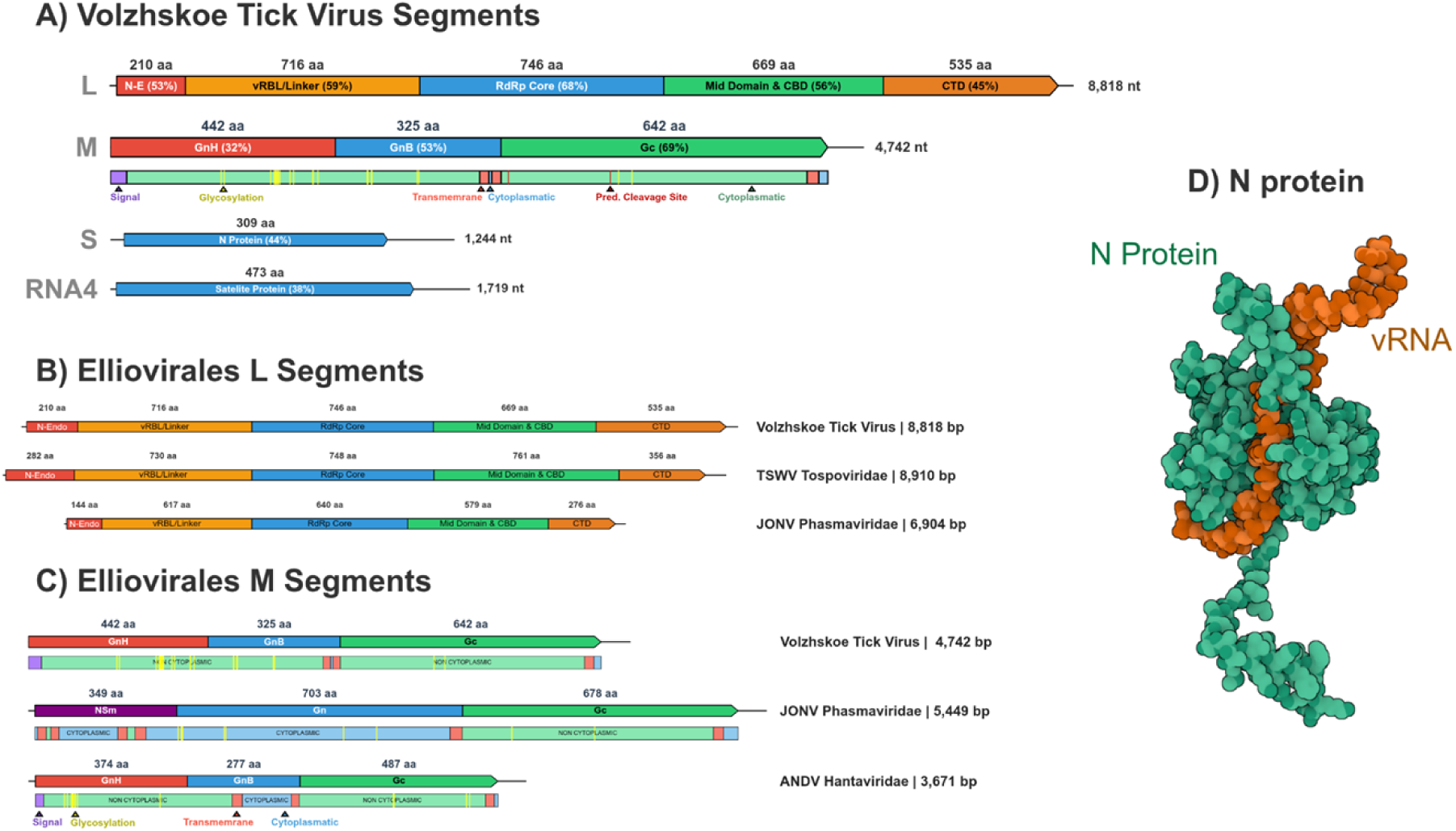
**A)** Schematic representation of the four genomic segments of Volzhskoe tick virus (VTV). Protein domains for the L- and M-polyproteins are annotated with their respective sequence conservation indices (100% is fully conserved). Below the M-segment glycoprotein, predicted hydrophobic and hydrophilic regions are displayed alongside identified N-glycosylation sites and putative proteolytic sites. Segments are not to scale for clarity **B)** Comparative domain architecture of the L-protein of *Volgoviridae* (VTV) relative to *Tospoviridae* and *Phasmaviridae* (representing canonical *Elliovirales* L-protein organization). Drawn to scale. **C)** Structural comparison of the M-segment precursor glycoprotein between *Volgoviridae* (VTV), *Jonchet virus* (genus *Jonvirus* of *Phasmaviridae*) and *Andes virus* of *Hantaviridae*. Drawn to scale. **D)** Predicted tertiary structure model of the nucleocapsid (N) protein in complex with viral single-stranded RNA.

Domain mapping indicates that, although all five domains in *Volgoviridae* and *Tospoviridae* are moderately larger than in other *Elliovirales*, a substantial part of this expansion is attributable to an enlarged CTD (∼560 residues). This domain is substantially longer than that of Tospoviridae (∼356 residues) and significantly exceeds the CTDs of other Elliovirales (typically under 280 residues). Structural predictions reveal that this CTD extension is predominantly occupied by an intrinsically disordered C-terminal tail, consistent with it having the lowest sequence conservation among all five L-protein domains.

Unlike the L segment, the structural organization of the M segment in Volgoviridae shows higher similarity to that of the family Hantaviridae.

For VTV, the predicted transmembrane domain architecture of the precursor protein includes an N-terminal signal peptide, two internal transmembrane domains, and a single C-terminal transmembrane domain. This arrangement mirrors the domain organization observed in Hantaviridae, suggesting proteolytic processing of the precursor glycoprotein into two distinct structural proteins: Gn and Gc. While putative protease cleavage sites are predicted for VTV and other species, their positions vary, so the actual cleavage sites cannot be reliably determined (S5 Fig).

Multiple sequence alignments across Volgoviridae species indicate that the Gn protein is further divided into two distinct domains, designated GnH and GnB. Boundaries between the GnH and GnB domains are annotated based on a combination of predicted structural features and a distinct shift in sequence conservation along the alignment. In VTV, the Gn protein has a total length of approximately 767 amino acids, while Gc comprises 487 residues. Within Gn, the GnH and GnB domains measure 442 and 325 residues, respectively.

Despite sharing higher overall structural similarity with Hantaviridae, the Volgoviridae precursor glycoprotein features a significantly longer Gn protein, reaching lengths comparable to those observed in certain *Jonvirus* (Phasmaviridae) members (e.g., 703 amino acids in Jonchet virus, JONV).

The conservation index (mean normalized Shannon entropy over gapless alignment columns: 100% = fully conserved) was calculated for each domain. The analysis reveals that the Gc protein and the GnB domain maintain sequence conservation indices of 69% and 53%, respectively. In contrast, the conservation index for the GnH domain decreases to 32%, indicating substantial interspecies variability.

The S segment of Volgoviridae ranges in length from 1,200 up to 1,600 nucleotides and consistently encodes a nucleocapsid protein (N protein) of approximately 316 amino acids (309 for VTV). Multiple sequence alignment across Volgoviridae species reveals that the N protein maintains a sequence conservation index of 44%. Structural modeling via the AlphaFold Server revealed a fold typical of Elliovirales N proteins, featuring a positively charged RNA-binding groove suitable for single-stranded RNA accommodation. Additionally, although secondary open reading frames (ORFs) were identified in select Volgoviridae species, these ORFs are not conserved across all species, and structural predictions for their encoded proteins yielded no reliable models.

The RNA4 segment ranges from 1,560 up to 2,000 nucleotides in length and encodes a single open reading frame (ORF) of approximately 485 amino acids. Across the Volgoviridae species, the RNA4-encoded protein exhibits a sequence conservation index of 38%. However, no confirmed homologs were identified outside the family, and structural modeling attempts yielded no reliable predictions.

At the terminal regions of genomic segments in the proposed family Volgoviridae, a conserved hexamer motif, 5′-AGTAGT-3′ (and its complementary forms, such as 5′-ACTACT-3′), was identified within the first 0-8 nucleotides from the physical ends. This motif is identified in all four segment types (L, M, S, and RNA4) and is predominantly found in viral groups VLV-3, VLV-10, as well as Soberanes and VTV. However, terminal sequences were not detected across all contigs and showed a strong bias toward the 5′ end of the coding chain, with complete 3′ termini being virtually absent.

### Global distribution of Volgoviridae

To evaluate the geographical distribution of the proposed family Volgoviridae, we combined metagenomic datasets generated in this study with publicly available sequences from the NCBI GenBank nucleotide (nt) database. Metagenomic hits were assigned to viral species based on a threshold of 95% amino acid identity to the L segment centroid sequences of the reference species. This threshold was supported by kernel density estimation (KDE) of the distribution of pairwise RdRp amino acid identities across all Volgoviridae sequences, which resolved four distinct troughs at 68.2%, 75.6%, 82.3% and 94.5% (S3 Fig). The trough at 94.5%, with only one pairwise comparison falling within ±2% of the minimum, was interpreted as the species demarcation boundary. The trough at 68.2% separates intra-genus from inter-genus (between-genera) comparisons and was therefore used as the genus demarcation boundary: Volzhskoe tick virus and Mpala tick virus (81% identity) constitute one genus (S4 Fig), Soberanes virus and VLV-3 (88%) a second, while Painter’s Point virus, Brønnøya virus, Haikou tick virus, VLV-10 and VLV-11 (pairwise identities 70–92%) form a third. Ubmeje virus and VLV-6 (≤65% identity to all other members) each represent a separate genus. This identity-based demarcation is fully concordant with the single-segment phylogenies of the L, M and S segments, further supporting the proposed genus-level classification.

This analysis revealed that individual species within Volgoviridae exhibit broad, worldwide distribution. For instance, Volzhskoe tick virus was identified across Europe (Fig 5), China, and Kenya. Brønnøya virus was detected in the United States, Europe, and Japan, while VLV-3 was extensively mapped across China as well as Eastern and Western Russia. In contrast, certain species exhibit restricted geographic distributions: Ubmeje virus has been detected exclusively in Sweden, whereas Soberanes virus and Painter’s Point virus are restricted to California.

**Fig 5.**
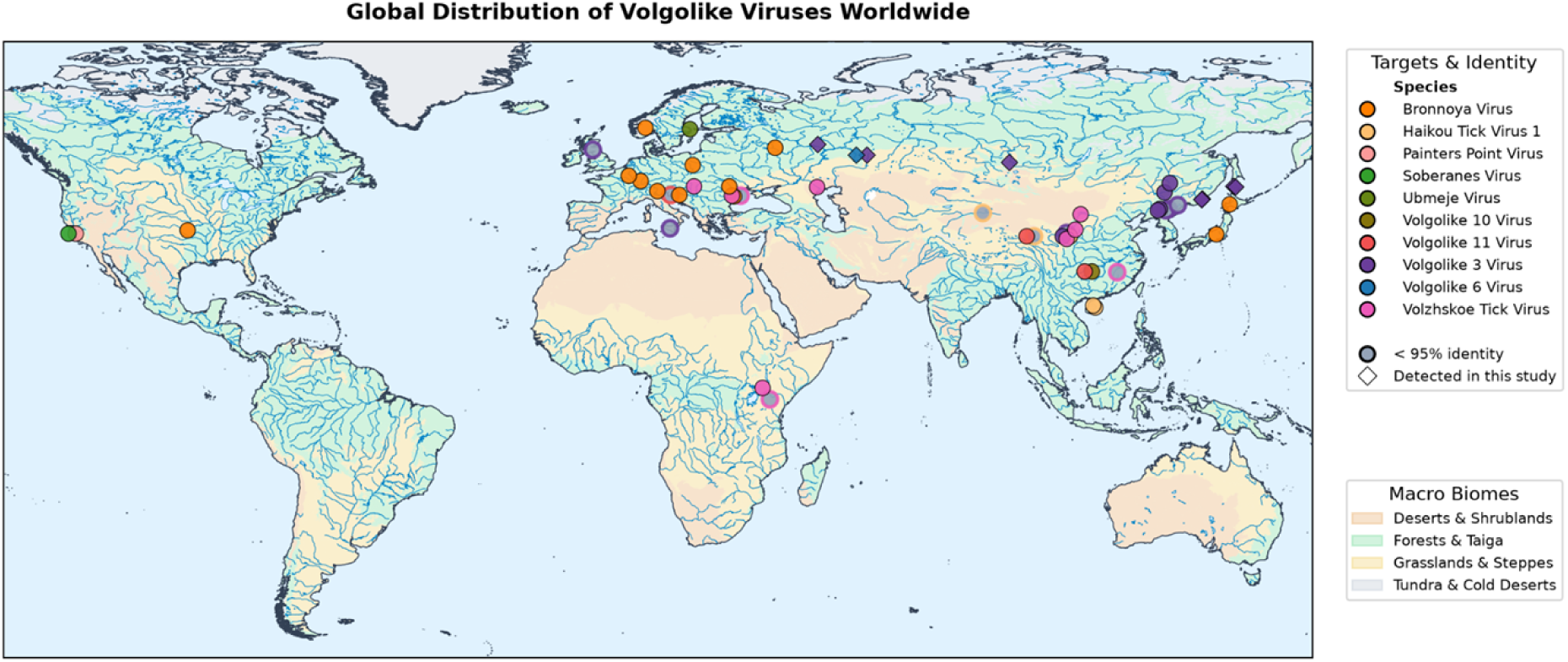
Global geographical distribution of the proposed family Volgoviridae. Geographical mapping of metagenomic sequence hits identified for Volgoviridae. Sequence hits are categorized into species using 95% amino acid identity threshold within the RdRp domain relative to the reference centroids established in this study. Multiple detections of the same species within a single location are represented by a single data point.

In Eastern Europe and Kenya, we observed the co-occurrence of Volzhskoe tick virus alongside a closely related, novel lineage that was not included in the primary dataset of this study. Similarly, in Eastern Russia, we detected both VLV-3 and a closely related, novel species, mirroring the pattern observed in Eastern Europe.

## Discussion

Recent studies using total RNA metagenomics have revealed that ticks harbor remarkably diverse viral lineages linking distantly related families.

In 2017, “Ixodes scapularis bunyavirus” (ISB) was first isolated from the ISE6 tick cell line as paired L and M segments (related to Wenzhou shrimp virus 2) [4], alongside Brønnøya tick virus from Norwegian *Ixodes ricinus* nymphs [5]. Subsequent surveys rapidly expanded this clade with global homologues: Volzhskoe tick virus (VTV) in Russia, Romania, Hungary [8], and Spain [7], Brønnøya virus in European *Ixodes ricinus* [5], Ubmeje virus in seabird ticks (*Ixodes uriae*) [6], and Mpala tick virus (MTV)[9] in Kenya.

Alongside these characterized members, accumulating large-scale metagenomic datasets repeatedly deposited scores of unassigned partial L and M segment assemblies from ticks worldwide. Despite high research interest, these studies hit a critical barrier: while *Bunyaviricetes* characteristically possess a tripartite genome, no study could recover the canonical nucleocapsid (S) segment. Recovering only L or L/M segments led to the long-standing assumption that these viruses had an atypical reduced genome structure.

In this study, through large-scale total RNA sequencing of tick populations combined with a graph-based statistical permutation test for segment co-occurrence, we resolved this long-standing genomic gap. Using this network-based co-occurrence framework, we first identified the nucleocapsid (S) segment of Volzhskoe-like virus 3 (VLV-3).

To systematically expand this family and evaluate its global genomic diversity, we screened external public sequencing archives comprising over 1,000 metagenomic datasets. This iterative homology mining detected VLV-3 homologs across more than 122 independent samples. Applying a 95% amino acid identity threshold within the RdRp domain, we delineated 11 viral species, nine represented by complete L-M-S-RNA4 genome sets.

Phylogenetic reconstruction of each segment alongside corresponding Elliovirales sequences yielded congruent tree topologies, confirming that these nine species belong to the same family.

Our metagenomic mining revealed that VLV-3 forms a single unified family alongside Soberanes virus and Painter’s Point virus [11]. Building on the recently deposited sequences of these viruses, including their additional “segments 1 and 2” (PP415827.1, PP415828.1), we show that these correspond to the S segment encoding the nucleocapsid and to a fourth segment, RNA4, establishing a family-wide quadripartite genome. Applying our graph permutation analysis to this expanded global dataset revealed that VLV-3, along with several other species within *Volgoviridae*, consistently co-occurs with RNA4. This confirms that the quadripartite genome architecture is a shared structural feature across multiple lineages of the family rather than an isolated anomaly.

Phylogenetic analysis revealed strong agreement among per-species phylogenetic trees for all segments, suggesting co-evolution of genomic segments and providing further support for these findings.

We propose the name *Volgoviridae* for this family, derived from the type genus *Volgovirus*, which refers to Volzhskoe tick virus — the family’s best-characterized and most widely distributed member.

Based on pairwise RdRp amino acid distances, we propose five genera within the family Volgoviridae, each named after its earliest-described or best-characterized representative. The genus *Volgovirus* comprises Volzhskoe tick virus and Mpala tick virus. The genus *Bronnovirus* comprises Brønnøya virus, Haikou tick virus, Painter’s Point virus, VLV-10 and VLV-11. The genus *Soberanesvirus* comprises Soberanes virus and VLV-3. VLV-6 and Ubmeje virus are the sole representatives of the remaining two genera, which are therefore monotypic.

Hard ticks (Ixodidae) comprise two major evolutionary lineages, Prostriata (genus *Ixodes*) and Metastriata (*Haemaphysalis*, *Hyalomma*, *Rhipicephalus* and relatives). The host records of Volgoviridae only partially reflect this division. *Soberanesvirus* and both monotypic genera have been detected exclusively in prostriate ticks: *Ixodes persulcatus* and *I. pacificus* for *Soberanesvirus*, *Ixodes* spp. for VLV-6, and the seabird tick *I. uriae* for Ubmeje virus. *Volgovirus* shows the opposite pattern, being associated solely with Metastriata — *Hyalomma marginatum* for Volzhskoe tick virus and three metastriate genera for Mpala tick virus. *Bronnovirus* is the only genus that spans both lineages, with members recorded in *Haemaphysalis* spp. as well as in *Ixodes pacificus* and *I. ricinus*. Thus, no viral genus corresponds one-to-one to a tick lineage, and the breadth of *Volgovirus* within Metastriata and of *Bronnovirus* across the deepest divide of Ixodidae is inconsistent with strict co-speciation — a pattern consistent with recurrent host switching in the evolution of Volgoviridae.

The discovery of the S and RNA4 segments in *Volgoviridae* raises the question of whether they represent genuine viral components or host-derived contaminants, such as vector RNA from the tick host. Topological congruence provides strong evidence against host contamination: because host-derived sequences would mirror the phylogeny of the tick vector, they would yield a discordant topology relative to the core viral segments. Instead, the phylogenetic trees of both the S and RNA4 segments mirror the branching pattern of the main viral genome, demonstrating high topological concordance with the L segment. This alignment confirms that both segments are integral components of the *Volgoviridae* genome, although the functional role of the RNA4 segment remains to be elucidated.

Analysis of terminal regions revealed a conserved 5′-AGTAGT-3′ hexamer (5′-AGUAGU-3′ in RNA form) within the first 0–8 nt of the physical ends of many L, M, S and RNA4 segments. The motif is embedded in the terminal consensus sequences of both sister families: the peribunyavirus genome begins with this hexamer (5′-AGUAGU…) [32] , while the hantavirus sequence (5′-UAGUAGUAG…) [33] contains it as a sliding window from position 2. The same element serves as the canonical terminal repeat of the phasmavirus genera *Feravirus* [34]. Its conservation across all four segment types is consistent with a single viral RdRp recognizing a shared terminal promoter on each segment, including the putative fourth segment.

Note the asymmetric coverage: the motif was detected predominantly at the 5′ end of the coding strand, whereas complete 3′ termini were virtually absent. This is expected for a segmented negative-sense RNA virus in metatranscriptomic data: the full terminal repeat is present at the 5′ ends of viral mRNAs (preceded by cap-snatched leaders), whereas only low coverage corresponds to the opposite end represented by the minor full-length vRNA/cRNA fraction. Therefore, the motif was not recovered in every contig, which is explained by incomplete end coverage and modifications introduced during library preparation.

Phylogenetically, *Volgoviridae* represents a distinct early-branching family within *Elliovirales*, forming a clade with aquatic arthropod viruses that is basal to *Tospoviridae*, *Fimoviridae*, *Peribunyaviridae*, and *Cruliviridae*, whereas *Hantaviridae* and *Phasmaviridae* form even more basal lineages. Interestingly, the L-segment phylogeny of *Elliovirales* indicates that *Volgoviridae* occupies a position closer to the root of this clade.

The *Volgoviridae* L-protein (∼3,000 aa) is expanded relative to other *Elliovirales* (∼2,100–2,300 aa). Domain mapping indicates that the L-protein expansion is distributed across all five domains, with the largest and most variable contribution from the C-terminal domain (∼560 aa). Structural modeling shows that this CTD is predominantly intrinsically disordered, suggesting it may serve as a flexible region engaged in host-factor interactions rather than a conserved catalytic role. Therefore, the length of L segment itself is not informative of the taxonomic position of the Volgoviridae.

Structural analysis of the M-segment precursor glycoprotein reveals an architecture intermediate between those of *Hantaviridae* and *Phasmaviridae*. The predicted transmembrane layout (signal peptide, two internal TMDs, and one C-terminal TMD) mirrors Hantaviridae, supporting canonical proteolytic processing into Gn and Gc structural proteins. However, the Gn protein is markedly elongated (∼ 767 aa in VTV) compared to 651 aa of Andes virus, reaching lengths comparable to JONV of Phasmaviridae. This extension is partitioned into a structurally conserved GnB domain (53% identity) and a hypervariable, inserted GnH domain (32% identity), which likely serves as host- or vector-interaction surface.

The mode of transmission of *Volgoviridae* species among ticks, as well as their capacity to infect vertebrate or non-tick hosts, remains an important open question. Investigations into Brønnøya-like viruses in European *Ixodes ricinus* from Romania and France [35] highlighted active circulation and intra-population reassortment. We obtained similar results for VLV-3, where co-phylogenetic comparison of all segments indicated frequent intraspecific reassortment events. Because Brønnøya virus and VLV-3 belong to distinct clades within *Volgoviridae*, we hypothesize that frequent intersegmental reassortment is a general characteristic of the entire family, strongly suggesting at least the capacity for horizontal transmission among tick vectors during co-feeding, and potentially a capacity to infect vertebrates. This horizontal vector versatility is further underscored by Mpala tick virus, which demonstrated an exceptionally broad host range across seven distinct tick species of Metastriata group. However, active reassortment appears to be strictly constrained within species boundaries, as evidenced by the topological congruence maintained across interspecific phylogenetic trees.

Tissue localization and vector distribution data provide critical insights into vector competence and viral persistence mechanisms. Published data on tissue tropism for specific Volgoviridae-related agents align with this framework: Painter’s Point virus has been detected in salivary glands and midguts across multiple developmental stages (including larvae) in both wild and laboratory-reared *Ixodes pacificus*, while Soberanes virus and Fuhai tick virus exhibit comparable vector distributions. The presence of these viruses in salivary glands and midguts confirms that ticks function as true biological vectors rather than mechanical carriers. Furthermore, viral detection across developmental stages demonstrates robust transstadial and transovarial maintenance. Together, these findings indicate that Volgoviridae members maintain autonomous persistence within tick populations independently of vertebrate amplification hosts.

Other researchers performed indirect immunofluorescence assays (IFA) [10] targeting the recombinant GnH domain across 200 sheep and goat sera and observed no reactivity. This indicates that Brønnøya-like viruses do not spill over into small ruminants, pointing instead to strict vector specialization within Ixodes ticks.

Nevertheless, there is currently no evidence of *Volgoviridae* sequences or specific antibodies being detected in any hosts other than ticks.

In summary, we propose the family *Volgoviridae* (type genus *Volgovirus*), comprising 11 species in five genera — nine represented by complete genomes. Its members carry a quadripartite genome (L, M, S, RNA4). By recovering the previously missing S and RNA4 segments, this work completes the genome architecture of a major lineage of tick-borne bunyaviruses that had been characterized exclusively by partial L and M segments.

## Data Availability

Reference sequences are available at Zenodo (DOI: https://doi.org/10.5281/zenodo.24514084. Files restricted during review, to be released upon publication) and have been submitted to GenBank (accession numbers pending). The list of analyzed SRA runs is provided in S1 Table.

## Author Contributions

N.P. designed the experiments, performed data analysis, and wrote the manuscript. D.K. and D.F. performed the primary data analysis and provided expert advice. A.Luk. and A.M. supervised the work. A.Luk., A.M., and S.A. critically revised the manuscript. P.K. performed the primary data analysis. J.G. performed the bioinformatic analysis. E.K., M.D., O.T., M.Let., and A.Let. carried out the laboratory experiments and optimized the protocols for material isolation. P.I. prepared the tick samples; J.S.-P. and A.V. prepared the samples and performed the sequencing. V.A., K.K., M.A., G.G., and M.Los. contributed to the organization of the study and the collection of material. A.A., A.S., N.T., E.P., M.K., L.M., and S.P. coordinated the work and provided the biological material. E.I. conceived and supervised the project. V.G. curated the data and acquired funding. All authors have read and approved the final version of the manuscript.

## Supporting Information

**S1 Fig. Phylogenetic position of *Volgoviridae* based on the M segment.** Maximum-likelihood tree of the families of the order *Elliovirales* inferred from the M-segment polyprotein alignment. Numbers at nodes indicate bootstrap support; the scale bar represents amino acid substitutions per site.

**S2 Fig. Co-phylogeny of VLV-3 genomic segments.** Tanglegrams comparing maximum-likelihood trees of VLV-3 segments for isolates represented by a single sequence in both trees: (A) L vs S, (B) L vs M, (C) L vs RNA4, (D) M vs RNA4. Nodes with bootstrap support <80% were collapsed into polytomies. Red lines connect the same isolate in both trees

**S3 Fig. Distribution of pairwise amino acid identities among *Volgoviridae* RdRp sequences.** Histogram of pairwise RdRp amino acid identities for all sequence pairs; the black curve shows the kernel density estimate. Vertical dashed lines mark distribution troughs at 68.2%, 75.6%, 82.3% and 94.5% identity. The troughs at 94.5% and 68.2% were used as species and genus demarcation thresholds, respectively.

**S4 Fig. Pairwise amino acid identity between *Volgoviridae* representatives.**

Heatmaps of pairwise amino acid identity (%) for (A) RdRp (L segment), (B) polyprotein (M segment), (C) N protein (S segment), and (D) RNA4-encoded protein. Species order is identical across panels. The genus demarcation threshold of 68.2% separates the five proposed genera.

**S5 Fig. Domain architecture and processing features of the M-segment precursor glycoprotein in nine *Volgoviridae* species.**

Schematic representation of the M segment for the reference isolates of the nine completely sequenced species. Bars show the glycoprotein domains as annotated in this study (signal peptide, GnH, GnB, Gc; boundaries indicated above the bars) and the transmembrane topology predicted with Phobius 1.01 (membrane-spanning regions, shown below the bars). Colored symbols mark predicted N-glycosylation sites (NetOGlyc-4.0) and putative proteolytic cleavage sites (ProP 1.0); arrows for Volzhskoe tick virus indicate the color coding, which applies to all panels. Note that predicted cleavage site positions vary between species, precluding reliable identification of the actual processing sites.

**S1 Table. Tick samples and public sequencing datasets analyzed in this study.** The table contains two sheets. “Local Data”: metadata for the tick samples collected in this study (tick species, collection location and date, pool composition) and the *Volgoviridae* segments detected in each sample. “External Data”: the NCBI SRA runs assembled in this study (SRA accession numbers) and the *Volgoviridae* segments detected in each run.

